# Mouse estrous cycle classifier: a multiple-instance learning framework for vaginal cytology staging

**DOI:** 10.64898/2026.12.11.773396

**Authors:** German Gutierrez Erives, Sydney Phillips, Allison N. Renwick, Casey L. Wilson, Mia E. Collins, Tiffini N. Lovell, Casey P. Rosenberg, Elijah Strauss, Richard Piet, Casey C. Nestor, Richard B. McCosh, Ana-Clara Bobadilla

## Abstract

Tracking the rodent estrous cycle by vaginal cytology is essential for interpreting hormone-sensitive findings in preclinical research. However, manual staging is labor-intensive and prone to inter-observer disagreement. Automated image classifiers can reduce this bottleneck, but existing whole-image models struggle when microscopes differ in magnification or when laboratories switch from multi-color histology dyes to rapid, single-color Methylene Blue smears. Here, we present a scale-normalized, tile-based deep learning framework that standardizes micrograph resolution in microns per pixel, isolates cellular regions automatically, and extracts morphological features using a pre-trained pathology vision model (UNI2-h). We curated a three-laboratory mouse Methylene Blue dataset (*N* = 4423 micrographs) alongside a mouse-only subset of the public polychromatic EstrousBank repository (*N* = 4926) and developed two multi-branch architectures (Hybrid Sigmoid and Positional TransMIL) that combine local detection of diagnostic cell types with overall slide cell proportions. In hold-out testing, our models achieved 89.0% accuracy (Macro F1 = 0.795) on EstrousBank and 78.5% accuracy (Macro F1 = 0.739) on Methylene Blue, outperforming convolutional benchmarks while restricting errors to biologically adjacent stages. Out-of-domain testing across staining protocols further demonstrated a substantial domain shift, highlighting the value of unified multi-stain training.

## Introduction

The rodent estrous cycle is a rapid, 4–5-day reproductive rhythm governed by fluctuating ovarian and pituitary hormones that broadly influence gene expression, synaptic plasticity, immune function, and behavior^1–3^. Because repeated blood sampling for hormone assays is invasive and stressful, vaginal lavage cytology remains the standard minimally invasive tool for tracking reproductive state in preclinical mouse studies^3–6^. Cycle stage (proestrus, estrus, metestrus, or diestrus) is defined by the relative abundance of three exfoliated cell types: nucleated epithelial cells (abundant in clusters during proestrus), anucleated cornified scales (dominating sheets in estrus), and leukocytes (infiltrating alongside cornified cells in metestrus and predominating in diestrus)^3,5,6^. Manual scoring, however, is slow and prone to inter-observer disagreement during transitional windows^3,6^.

Routine cytological protocols also vary widely across laboratories. Whereas histology facilities frequently use multi-step polychromatic stains such as Hematoxylin and Eosin (H&E), Giemsa, or Shorr to differentially color nuclei and cytoplasm, many behavioral and neuroendocrine laboratories rely on rapid, aqueous Methylene Blue^3–5^. Methylene Blue is inexpensive, avoids alcohol fixation, and stains smears within seconds, but yields uniform blue-to-violet images lacking multi-color contrast and often containing uneven dye intensity or precipitate. Moreover, laboratories image smears across varied microscopes, objectives (4 × to 10 ×), camera adapters, and digital zoom settings, creating substantial cross-site differences in apparent cell size^7,8^.

Earlier automated classifiers applied convolutional neural networks (CNNs) to whole micrographs and achieved strong accuracy on curated multi-stain collections such as EstrousBank^3,9^. However, downsampling entire slides blurs cellular morphology, retains empty glass background, and fails across differing magnifications. In digital pathology, tile-based multiple-instance learning (MIL) paired with self-supervised vision transformer (ViT) foundation models addresses this bottleneck by analyzing small cellular patches without manual cell-level labels^8,10–14^. Models pre-trained on millions of tissue tiles (such as UNI^15^, Virchow2^16^, and related encoders^17–20^) capture detailed cellular geometry, yet vaginal smears pose three specific hurdles^21^: frozen encoders remain sensitive to uncalibrated magnifications^8,15,16^; fluid-suspended smears scatter cells arbitrarily rather than forming intact tissue architecture^11,20–22^; and softmax attention forces slide weights to sum to one^12^, inflating background tiles when a stage’s diagnostic cells are absent^11^.

To bridge these gaps, we curated two distinct image datasets, a three-laboratory mouse Methylene Blue dataset (*N* = 4423) alongside a mouse-only subset (*N* = 4926) of the polychromatic EstrousBank dataset^3^. We built a scale-normalized MIL workflow that calibrates micrographs to a common microns-per-pixel (MPP) resolution, isolates cellular foreground, and encodes tiles with frozen UNI2-h^15,18^. We then compared two multi-branch networks, Hybrid Sigmoid and Positional TransMIL^22^, that combine independent per-stage tile scoring^12^ with slide-wide cellular context. Using 5-fold cross-validation, architectural ablations, and out-of-domain testing across staining protocols against classical and convolutional benchmarks^3^, we evaluated how physical scale, slide composition, and staining protocol govern automated staging.

## Results

### Dataset curation, phase distributions, and multi-laboratory composition

To evaluate automated mouse estrous staging across staining protocols, we compiled a mouse-specific subset (*N* = 4926) of the public polychromatic EstrousBank repository (H&E, Giemsa, and Shorr stains; excluding rat samples)^3^ alongside a newly curated three-laboratory monochromatic Methylene Blue dataset (*N* = 4423; Fig. 1).

**Figure 1.**
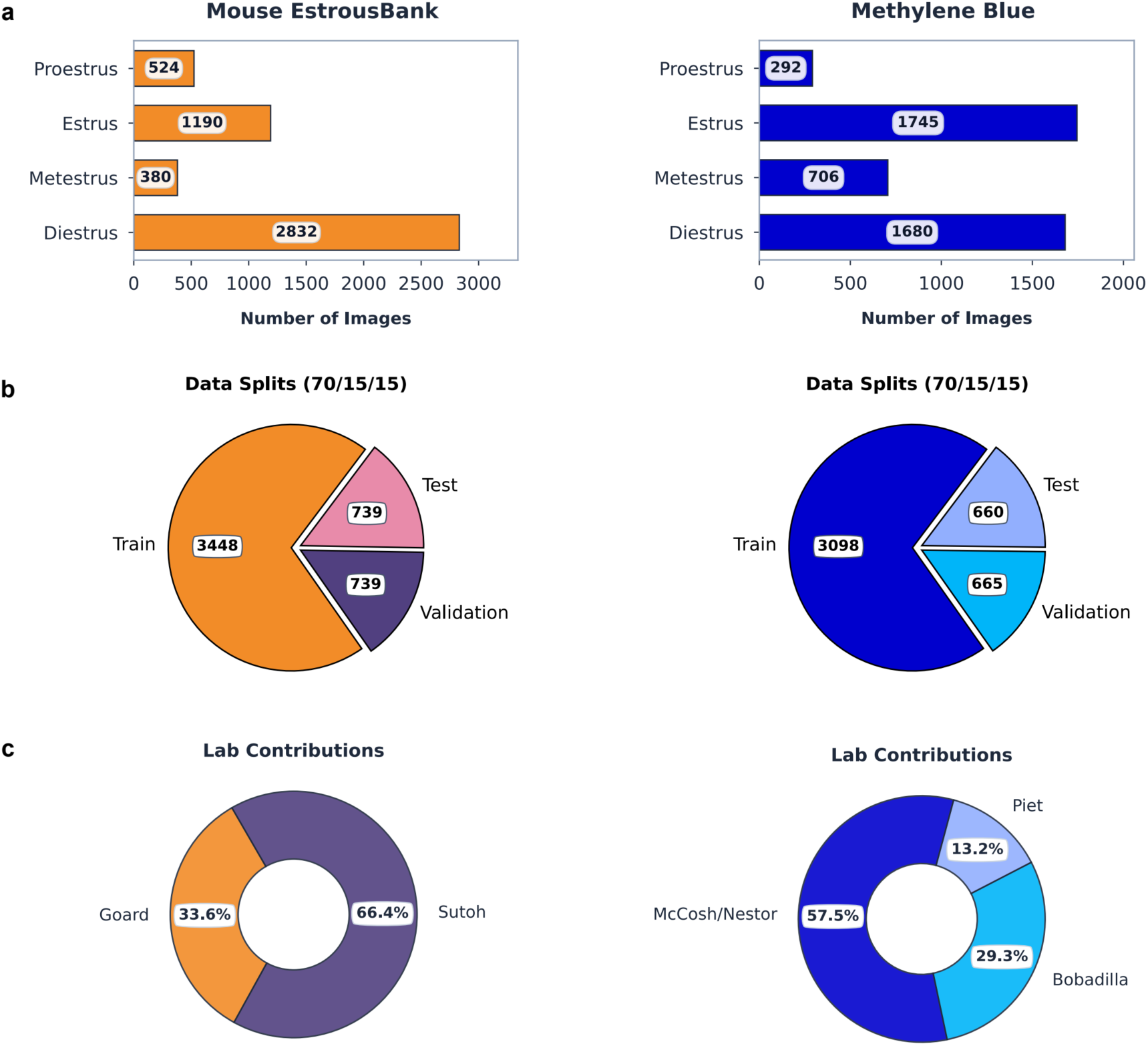
Dataset composition, partitions, and institutional contributions for the mouse EstrousBank (N = 4926; left) and Methylene Blue (N = 4423; right) cohorts. (a) Micrograph counts per estrous cycle stage (proestrus, estrus, metestrus, and diestrus). (b) Stratified dataset partitions into training (70%), validation (15%), and hold-out test (15%) splits. (c) Percentage of micrographs contributed by each participating laboratory.

Both cohorts exhibited pronounced stage imbalances reflecting natural estrous phase durations (Fig. 1a). In EstrousBank (*N* = 4926), stage counts comprised proestrus (524; 10.6%), estrus (1190; 24.2%), metestrus (380; 7.7%), and diestrus (2832; 57.5%). In Methylene Blue (*N* = 4423), stage counts comprised proestrus (292; 6.6%), estrus (1745; 39.5%), metestrus (706; 16.0%), and diestrus (1680; 38.0%). Each cohort was partitioned using a stratified 70/15/15 split into training, validation, and hold-out test sets (EstrousBank: 3448/739/739, with one test slide lacking foreground tissue excluded from evaluation [*N* = 738]; Methylene Blue: 3098/665/660; Fig. 1b). Across laboratories (Fig. 1c), mouse EstrousBank comprised Sutoh (66.4%) and Goard (33.6%)^3,9^, whereas Methylene Blue spanned McCosh/Nestor (57.5%), Bobadilla (29.3%), and Piet (13.2%), capturing substantial optical and staining heterogeneity.

### Scale-normalized patch extraction and multiple-instance feature encoding

Because participating laboratories captured micrographs using diverse objectives, zoom settings, and camera sensors, raw images varied markedly in apparent cellular diameter and field of view (Fig. 2a). To prevent magnification-dependent artifacts, we standardized raw micrographs to a uniform physical microns-per-pixel (MPP) scale before tiling so that leukocytes, cornified cells, and nucleated epithelial cells shared consistent physical dimensions across sources (Fig. 2b).

**Figure 2.**
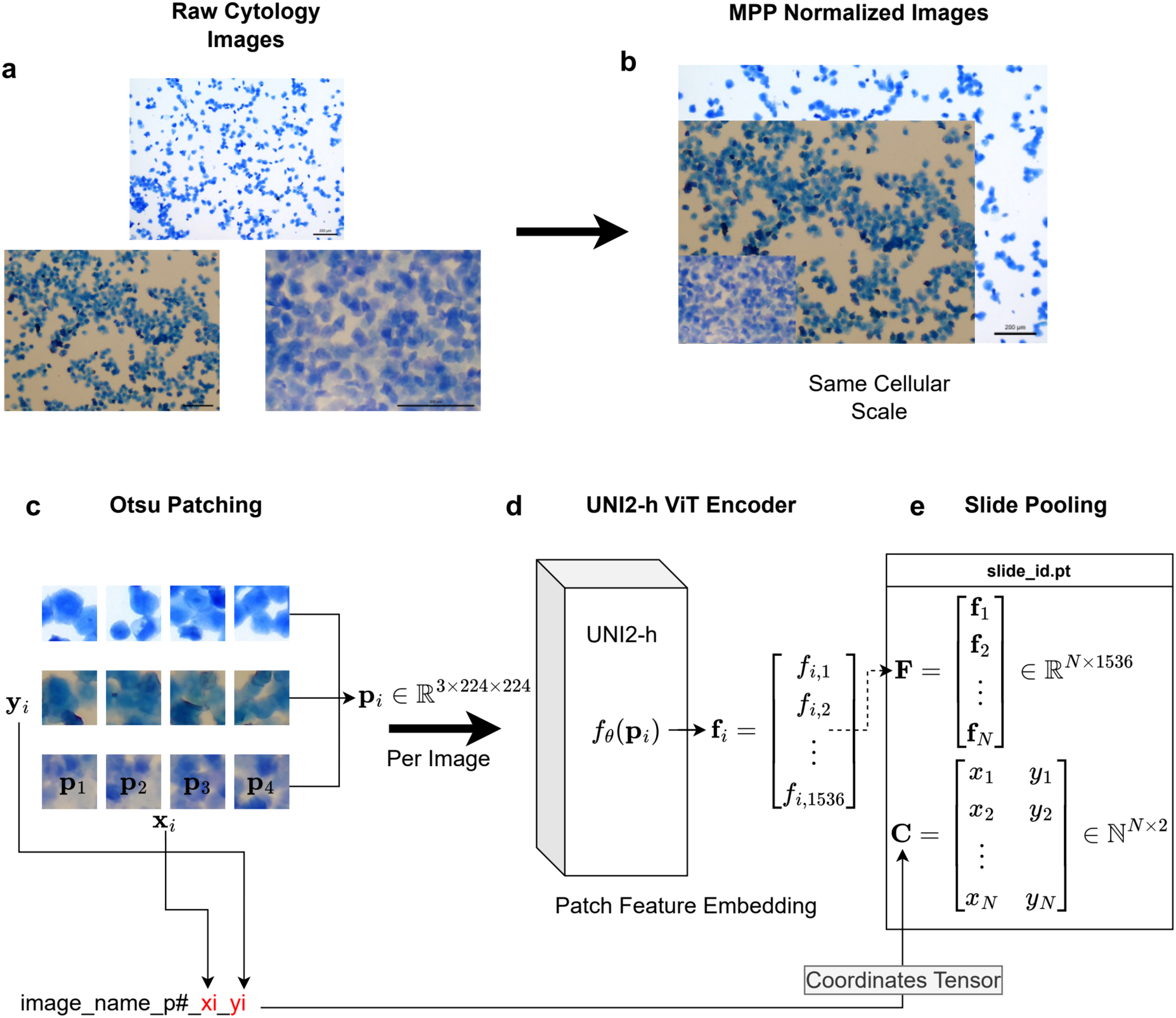
Cytology image pre-processing and feature extraction pipeline. (a) Representative Methylene Blue mouse vaginal lavage micrographs acquired across participating laboratories. (b) Micrographs rescaled to a uniform microns-per-pixel (MPP) physical resolution. (c) Foreground patches (**p**_i_ ∈ ℝ^3×224×224^) and spatial origin coordinates (x_i_, y_i_) extracted via Otsu thresholding. (d) Patch feature extraction via the frozen UNI2-h vision transformer encoder f_θ_(**p**_i_), yielding 1536-dimensional embeddings (**f**_i_). (e) Slide-level pooling of patch embeddings into a feature bag matrix (**F** ∈ ℝ^N×1536^) and coordinate tensor (**C** ∈ ℕ^N×2^).

Cellular foreground regions were then isolated from empty glass background using automated global Otsu thresholding on the hue, saturation, value (HSV) saturation channel^8,15,23^ and divided into non-overlapping patches upsampled to 224 × 224 pixels (px) with preserved spatial coordinates (Fig. 2c). Each tile was encoded by the frozen UNI2-h vision transformer^15,18^ into a 1536-dimensional morphological embedding (Fig. 2d), and all tile embeddings and coordinates from a slide were stored as a unified PyTorch tensor file for multiple-instance learning (Fig. 2e; see Methods).

### Multi-branch attention architectures for cytological stage classification

Because staging depends on recognizing mixed cell populations across variable numbers of tissue tiles without cell-level labels, we framed whole-slide classification as a weakly supervised multiple-instance learning (MIL) problem^10,11^. We developed two multi-branch networks that disentangle stage-specific cellular signatures while retaining whole-slide composition: the lightweight Hybrid Sigmoid network (Fig. 3) and the spatially aware Positional TransMIL network^22^ (Fig. 4).

**Figure 3.**
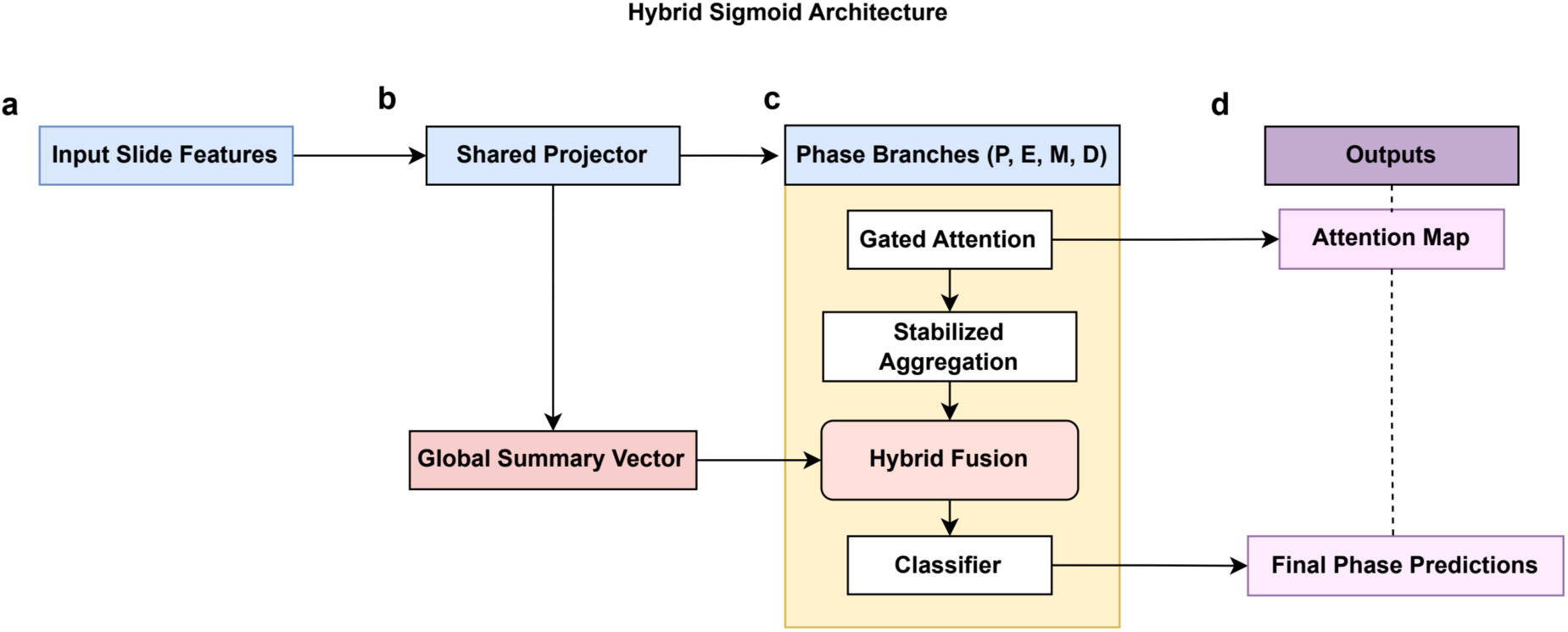
Architecture of the Hybrid Sigmoid multiple-instance learning (MIL) network. (a) Input slide feature bag from the frozen UNI2-h encoder. (b) Shared projector and pooled slide-wide global summary vector. (c) Parallel phase branches for proestrus (P), estrus (E), metestrus (M), and diestrus (D), each comprising gated attention, stabilized aggregation, hybrid fusion with the global summary vector, and a linear classifier. (d) Model outputs comprising the spatial attention map and final phase predictions. To test whether encoding cell layout and long-range spatial interactions improves accuracy on fluid-suspended smears, we built Positional TransMIL^22^ (Fig. 4). Alongside Input Slide Features, Positional TransMIL ingests patch spatial Coordinates through a Shared Projector and two-dimensional (2D) Positional Encoding module^24^ (Fig. 4a), then models slide-wide inter-patch interactions via a two-layer, four-head Transformer Encoder^14,24^ (Fig. 4b). An updated Global Summary Vector is pooled from the contextualized Transformer tokens (Fig. 4c). These tokens then pass through the same four Phase Branches, which apply Gated Attention, Stabilized Aggregation, Hybrid Fusion, and branch Classifiers (Fig. 4d) to yield the spatial Attention Map and Final Phase Predictions (Fig. 4e; see Methods).

**Figure 4.**
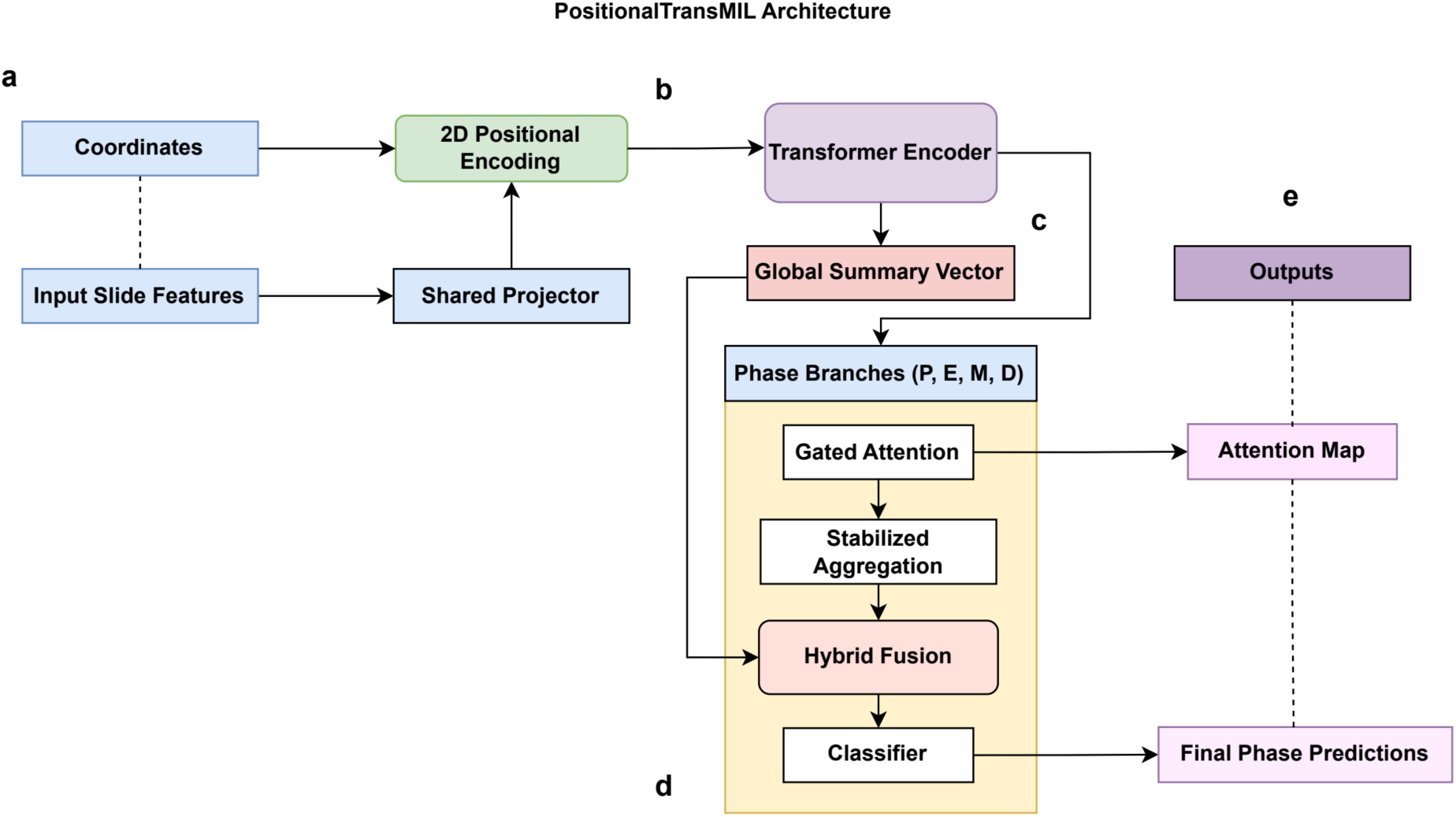
Architecture of the Positional TransMIL network. (a) Dual slide-level inputs (patch spatial coordinates and input slide features) routed into the shared projector and two-dimensional (2D) positional encoding modules. (b) Two-layer, four-head Transformer encoder for inter-patch self-attention. (c) Slide-wide global summary vector pooled from the Transformer encoder outputs. (d) Parallel phase branches (P, E, M, D) containing gated attention, stabilized aggregation, hybrid fusion, and a branch classifier. (e) Model outputs comprising the spatial attention map and final phase predictions.

In the Hybrid Sigmoid architecture (Fig. 3), Input Slide Features from UNI2-h are compressed by a Shared Projector into compact patch representations (Fig. 3a,b). From these projected patches, an unweighted Global Summary Vector is averaged across the entire slide to capture baseline cellular composition (Fig. 3b). In parallel, the projected tiles enter four independent Phase Branches corresponding to proestrus, estrus, metestrus, and diestrus (Fig. 3c). Within each branch, Gated Attention^12^ assigns each tile an unnormalized sigmoid importance weight, and Stabilized Aggregation computes a weighted average of relevant cellular features without forcing weights across empty smears to sum to unity (see Methods). Each branch summary is then combined with the Global Summary Vector via Hybrid Fusion and scored by a branch Classifier to produce the Final Phase Predictions alongside a slide-level spatial Attention Map (Fig. 3d).

### Cross-validation training dynamics and convergence stability

Across 5-fold stratified cross-validation over 40 epochs (Fig. 5), Hybrid Sigmoid exhibited smooth, tightly coupled training and validation loss reductions with narrow inter-fold spread on both EstrousBank (*N* = 4187; validation vs. training loss plateauing near 0.13 vs. 0.10, ∼ 87.9% validation accuracy; Fig. 5a,b) and multi-laboratory Methylene Blue (*N* = 3763; 0.13 vs. 0.09, ∼ 87.6% validation accuracy; Fig. 5a,b). Positional TransMIL converged faster initially but developed mild overfitting, plateauing with a wider validation-to-training loss gap on both EstrousBank (0.16 vs. 0.09, ∼ 87.6% validation accuracy) and Methylene Blue (0.14 vs. 0.06, ∼ 88.3% validation accuracy). These learning curves indicate tighter generalization margins for Hybrid Sigmoid. For each architecture and cohort, the lowest validation-loss checkpoint from each of the five folds was retained and combined into a five-model ensemble whose averaged stage probabilities were used for all hold-out test evaluations (see Methods).

**Figure 5.**
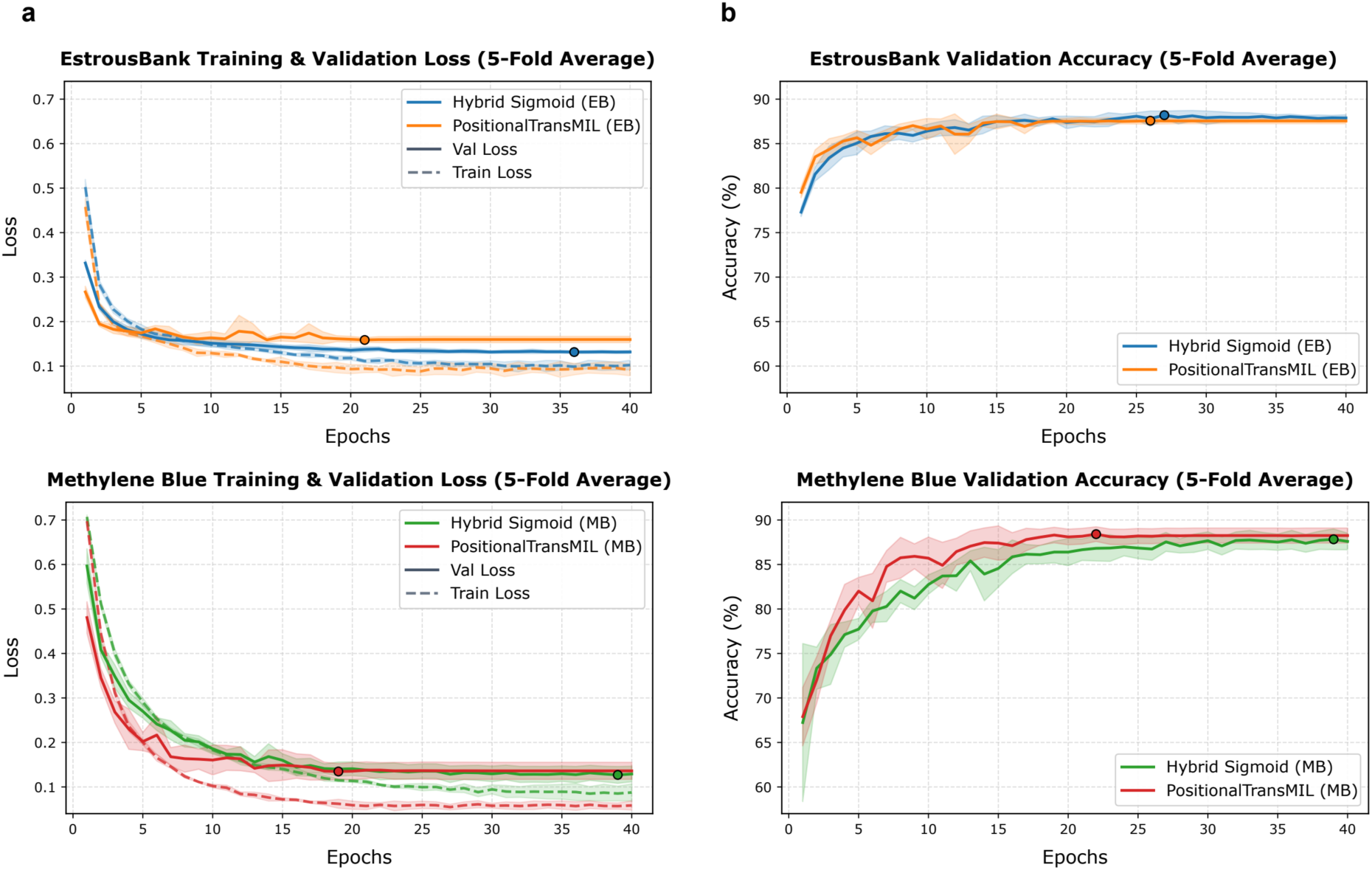
Five-fold cross-validation training and validation trajectories across 40 epochs. Optimization curves comparing Hybrid Sigmoid and Positional TransMIL on the mouse EstrousBank (N = 4187; top row) and Methylene Blue (N = 3763; bottom row) development cohorts. (a) Training and validation loss trajectories across epochs. (b) Validation classification accuracy (%) across epochs. Curves show the mean across n = 5 stratified folds, shaded bands indicate ±1 standard deviation (s.d.), and circles mark the epoch of lowest mean validation loss (a) or highest mean validation accuracy (b).

### Comprehensive benchmarking, ablation analysis, and out-of-domain testing

We benchmarked five-fold ensembles of Hybrid Sigmoid and Positional TransMIL on the isolated hold-out test sets (*N* = 738 EstrousBank; *N* = 660 Methylene Blue) against an ablated variant lacking global context fusion (Hybrid_Sigmoid_Ab), a Support Vector Machine (SVM) on pooled UNI2-h embeddings (SVM_Baseline), and EstrousNet^3^ (Table 1). Each model was evaluated under both in-domain testing (trained and tested on the same staining cohort) and out-of-domain testing (trained on one staining cohort and tested directly on the other without retraining). Models were ranked by Macro F1 (which weights all four stages equally so abundant phases do not mask errors on rarer transitional phases, unlike overall accuracy) alongside per-phase F1, accuracy, and Expected Calibration Error (ECE; measuring how closely predicted confidence scores match actual accuracy, where lower values indicate better calibration)^20,25^.

**Table 1.** Performance comparison of classification models across estrous cycle cytology hold-out test sets. Evaluated architectures include the Hybrid Sigmoid network (Hybrid_Sigmoid), an ablated variant without the global mean context vector (Hybrid_Sigmoid_Ab), Positional TransMIL (Positional_TransMIL), EstrousNet, and a Support Vector Machine baseline (SVM_Baseline). Models are grouped by evaluation regime (in-domain, trained and tested on the same stain, vs. out-of-domain, trained on one stain and tested directly on the other) and ranked in descending order by Macro F1 score across the mouse-filtered EstrousBank test set (N = 738; polychromatic H&E, Giemsa, and Shorr stains) and the multi-laboratory Methylene Blue test set (MetBlu, N = 660; monochromatic Methylene Blue stain). *Denotes that the pre-trained EstrousNet benchmark was trained on the complete dual-species (rat and mouse) EstrousBank repository prior to evaluation on the mouse-only test set. Phase-specific F1 scores are reported alongside overall classification accuracy and Expected Calibration Error (ECE).

| **Model** | **Regime** | **Train set** | **Test set** | **Macro F1** | **Proestrus F1** | **Estrus F1** | **Metestrus F1** | **Diestrus F1** | **Accuracy** | **ECE** |
|---|---|---|---|---|---|---|---|---|---|---|
| Hybrid_Sigmoid | In-domain | EstrousBank | EstrousBank | 0.795 | 0.733 | 0.905 | 0.594 | 0.946 | 0.890 | 0.119 |
| Positional_TransMIL | In-domain | EstrousBank | EstrousBank | 0.784 | 0.733 | 0.894 | 0.562 | 0.945 | 0.885 | 0.064 |
| SVM_Baseline | In-domain | EstrousBank | EstrousBank | 0.783 | 0.700 | 0.875 | 0.621 | 0.936 | 0.874 | 0.027 |
| Hybrid_Sigmoid_Ab | In-domain | EstrousBank | EstrousBank | 0.775 | 0.711 | 0.897 | 0.551 | 0.941 | 0.881 | 0.127 |
| Positional_TransMIL | In-domain | MetBlu | MetBlu | 0.739 | 0.596 | 0.797 | 0.718 | 0.844 | 0.785 | 0.060 |
| Hybrid_Sigmoid | In-domain | MetBlu | MetBlu | 0.737 | 0.583 | 0.787 | 0.733 | 0.846 | 0.785 | 0.043 |
| SVM_Baseline | In-domain | MetBlu | MetBlu | 0.734 | 0.558 | 0.799 | 0.699 | 0.878 | 0.797 | 0.111 |
| Hybrid_Sigmoid_Ab | In-domain | MetBlu | MetBlu | 0.733 | 0.602 | 0.791 | 0.710 | 0.828 | 0.776 | 0.091 |
| SVM_Baseline | Out-of-domain | MetBlu | EstrousBank | 0.410 | 0.000 | 0.535 | 0.286 | 0.820 | 0.691 | 0.111 |
| Hybrid_Sigmoid | Out-of-domain | MetBlu | EstrousBank | 0.371 | 0.163 | 0.300 | 0.209 | 0.810 | 0.534 | 0.121 |
| Hybrid_Sigmoid_Ab | Out-of-domain | MetBlu | EstrousBank | 0.370 | 0.222 | 0.182 | 0.217 | 0.859 | 0.560 | 0.045 |
| Positional_TransMIL | Out-of-domain | EstrousBank | MetBlu | 0.363 | 0.167 | 0.561 | 0.031 | 0.695 | 0.533 | 0.136 |
| EstrousNet | In-domain* | EstrousBank* | EstrousBank | 0.362 | 0.214 | 0.378 | 0.164 | 0.691 | 0.524 | 0.123 |
| Hybrid_Sigmoid_Ab | Out-of-domain | EstrousBank | MetBlu | 0.356 | 0.169 | 0.557 | 0.016 | 0.683 | 0.524 | 0.050 |
| Hybrid_Sigmoid | Out-of-domain | EstrousBank | MetBlu | 0.350 | 0.146 | 0.553 | 0.045 | 0.655 | 0.511 | 0.112 |
| Positional_TransMIL | Out-of-domain | MetBlu | EstrousBank | 0.323 | 0.143 | 0.291 | 0.181 | 0.678 | 0.421 | 0.336 |
| EstrousNet | Out-of-domain | EstrousBank* | MetBlu | 0.196 | 0.029 | 0.167 | 0.121 | 0.468 | 0.309 | 0.306 |
| SVM_Baseline | Out-of-domain | EstrousBank | MetBlu | 0.177 | 0.000 | 0.157 | 0.000 | 0.549 | 0.394 | 0.248 |

On EstrousBank in-domain testing (*N* = 738; Table 1), Hybrid Sigmoid ranked first (Macro F1 = 0.795, accuracy = 89.0%, ECE = 0.119; phase F1: proestrus 0.733, estrus 0.905, metestrus 0.594, diestrus 0.946), followed closely by Positional TransMIL (Macro F1 = 0.784, accuracy = 88.5%, ECE = 0.064). Removing global context in Hybrid_Sigmoid_Ab lowered performance (Macro F1 = 0.775, accuracy = 88.1%, ECE = 0.127; metestrus F1 0.551), supporting the value of slide-wide proportions. Among non-MIL benchmarks, SVM_Baseline performed competitively (Macro F1 = 0.783, accuracy = 87.4%, ECE = 0.027), whereas EstrousNet scored substantially lower (Macro F1 = 0.362, accuracy = 52.4%, ECE = 0.123).

On Methylene Blue in-domain testing (*N* = 660; Table 1), Positional TransMIL ranked first (Macro F1 = 0.739, accuracy = 78.5%, ECE = 0.060; phase F1: proestrus 0.596, estrus 0.797, metestrus 0.718, diestrus 0.844), followed closely by Hybrid Sigmoid (Macro F1 = 0.737, accuracy = 78.5%, ECE = 0.043; metestrus F1 0.733), which achieved the lowest calibration error on this cohort. Removing global context in Hybrid_Sigmoid_Ab again lowered performance (Macro F1 = 0.733, accuracy = 77.6%, ECE = 0.091; metestrus F1 0.710). For the non-MIL benchmark, SVM_Baseline reached comparable overall scores (Macro F1 = 0.734, accuracy = 79.7%, ECE = 0.111). Both full MIL architectures also achieved higher metestrus F1 on Methylene Blue (0.718 and 0.733) than on EstrousBank (0.562 and 0.594). In out-of-domain testing, performance dropped markedly across all models in both directions, confirming a strong colorimetric domain gap (Table 1). When trained on Methylene Blue and tested on EstrousBank, SVM_Baseline achieved the highest aggregate score (Macro F1 = 0.410, accuracy = 69.1%, ECE = 0.111) but failed completely on proestrus (F1 = 0.000), whereas Hybrid Sigmoid (Macro F1 = 0.371, accuracy = 53.4%, ECE = 0.121), Hybrid_Sigmoid_Ab (Macro F1 = 0.370, accuracy = 56.0%, ECE = 0.045), and Positional TransMIL (Macro F1 = 0.323, accuracy = 42.1%, ECE = 0.336) retained non-zero sensitivity across all four stages. Conversely, when trained on EstrousBank and tested on Methylene Blue, the MIL models ranked highest, led by Positional TransMIL (Macro F1 = 0.363, accuracy = 53.3%, ECE = 0.136), Hybrid_Sigmoid_Ab (Macro F1 = 0.356, accuracy = 52.4%, ECE = 0.050), and Hybrid Sigmoid (Macro F1 = 0.350, accuracy = 51.1%, ECE = 0.112), though metestrus detection nearly collapsed (F1 ≤ 0.045); both non-MIL baselines degraded further, with EstrousNet (Macro F1 = 0.196, accuracy = 30.9%, ECE = 0.306) and SVM_Baseline (Macro F1 = 0.177, accuracy = 39.4%, ECE = 0.248; proestrus and metestrus F1 = 0.000) failing to generalize.

### Phase-level error patterns and threshold-independent discrimination on hold-out test sets

To inspect stage confusions and decision boundaries, we analyzed hold-out confusion matrices and one-versus-rest receiver operating characteristic area under the curve (ROC AUC) for the top-ranked model on each cohort (Fig. 6): Hybrid Sigmoid on EstrousBank (Fig. 6a) and Positional TransMIL on Methylene Blue (Fig. 6b). In each confusion matrix, rows correspond to true consensus labels summing to each stage’s hold-out slide count, columns correspond to predicted labels, and diagonal entries indicate correct classifications.

**Figure 6.**
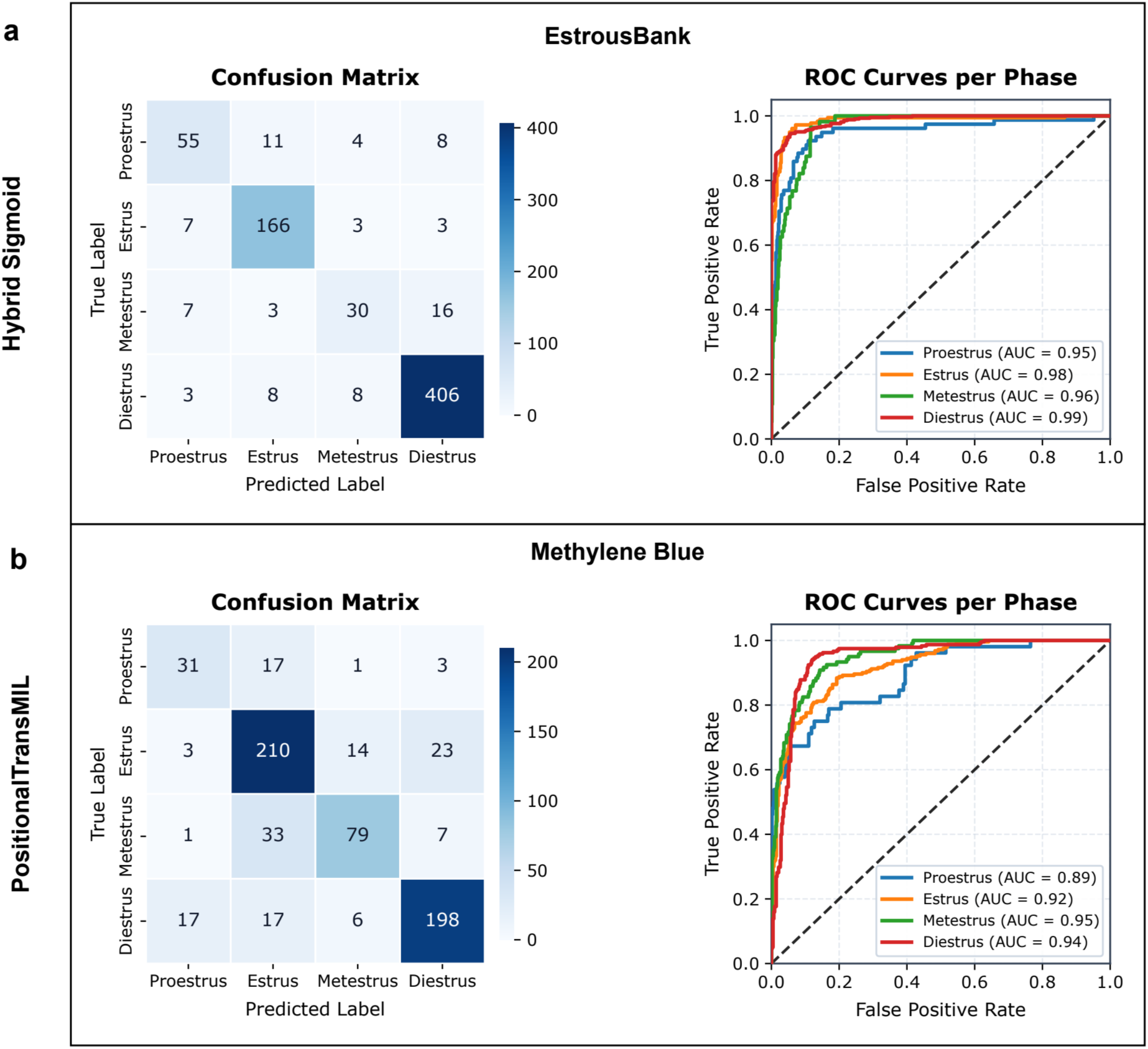
Hold-out test set confusion matrices and receiver operating characteristic (ROC) curves for the top-performing model on each cohort. Each panel shows raw-count confusion matrices across proestrus, estrus, metestrus, and diestrus (left; rows denote true consensus labels summing to each phase total, columns denote predicted labels, and diagonal cells indicate correct classifications) and one-versus-rest per-phase ROC curves with area under the curve (AUC) scores (right). (a) Hybrid Sigmoid evaluated on the mouse EstrousBank test set (N = 738 slides: 78 proestrus, 179 estrus, 56 metestrus, and 425 diestrus). (b) Positional TransMIL evaluated on the Methylene Blue test set (N = 660 slides: 52 proestrus, 250 estrus, 120 metestrus, and 238 diestrus).

Misclassifications occurred primarily between biologically adjacent stages rather than opposing physiological states (Fig. 6a,b). The EstrousBank hold-out test set (*N* = 738) comprised 78 proestrus, 179 estrus, 56 metestrus, and 425 diestrus slides. On this cohort, Hybrid Sigmoid (Fig. 6a) correctly classified 55/78 proestrus, 166/179 estrus, 30/56 metestrus, and 406/425 diestrus slides. Remaining errors fell mainly into adjacent stages, including true proestrus misclassified as estrus (11) or diestrus (8) and true metestrus misclassified as diestrus (16). Across all four stages, Hybrid Sigmoid achieved high one-versus-rest ROC AUC (0.95 proestrus, 0.98 estrus, 0.96 metestrus, and 0.99 diestrus; Fig. 6a).

The Methylene Blue hold-out test set (*N* = 660) comprised 52 proestrus, 250 estrus, 120 metestrus, and 238 diestrus slides. On this cohort, Positional TransMIL (Fig. 6b) correctly classified 31/52 proestrus, 210/250 estrus, 79/120 metestrus, and 198/238 diestrus slides. Remaining errors again concentrated along adjacent or transitional boundaries, including true proestrus misclassified as estrus (17), true metestrus misclassified as estrus (33), true estrus misclassified as metestrus (14) or diestrus (23), and true diestrus misclassified as proestrus (17) or estrus (17). Across all four stages, Positional TransMIL achieved strong one-versus-rest ROC AUC (0.89 proestrus, 0.92 estrus, 0.95 metestrus, and 0.94 diestrus; Fig. 6b), with broader metestrus representation in Methylene Blue (16.0% vs. 7.7% in EstrousBank; Fig. 1a) supporting substantially higher metestrus F1 (Table 1). The runner-up MIL architecture on each cohort showed closely comparable ROC AUC (Positional TransMIL on EstrousBank: 0.95–0.99; Hybrid Sigmoid on Methylene Blue: 0.88–0.95).

### Live microscope overlay application for real-time staging and data curation

To deploy our pre-trained Methylene Blue classifiers directly at the microscope without manual image export or file management, we developed the Mouse Estrous Cycle Classifier (MECC) Overlay desktop application (Supplementary Figs. S1–S2). Rather than requiring saved micrographs to be imported post hoc, the application places a resizable, transparent frame over any live microscope camera feed to classify the active field of view on demand using either Hybrid Sigmoid or Positional TransMIL (Supplementary Fig. S2). Researchers can operate the tool in a lightweight Quick Inference Mode for immediate, unlogged stage previews during routine animal screening, or in a structured Data Collection Mode for blinded longitudinal studies (Supplementary Fig. S1). In Data Collection Mode, the experimenter reviews each live model prediction and confidence score, either confirming the suggested stage or overriding it with one of the four canonical phases while the software automatically pairs captured viewport images with human-verified stage records for downstream analysis and future model refinement (Supplementary Fig. S2; see Methods).

## Discussion

Automated estrous staging across laboratories requires overcoming variable microscope magnifications and divergent cytological stains^7,8^. Here, we introduced a scale-normalized, weakly supervised MIL workflow that standardizes physical image resolution (MPP), extracts morphological tile embeddings from frozen UNI2-h^15^, and classifies slides via multi-branch gated attention^12^. Across mouse EstrousBank (*N* = 4926)^3^ and our three-laboratory Methylene Blue cohort (*N* = 4423), our framework reached 89.0% accuracy (Macro F1 = 0.795) on EstrousBank and 78.5% accuracy (Macro F1 = 0.739) on Methylene Blue without cell-level labels or backbone fine-tuning.

Standardizing physical cellular scale proved vital for cross-laboratory generalization^15,21^. Varied objectives (4 × –10 ×), camera adapters, and digital zoom settings introduced more than twofold pixel-spacing variation across participating laboratories. Because distinguishing small leukocytes from larger epithelial cells depends directly on physical size, uncalibrated images confound cellular morphology with acquisition hardware^8,16^. Calibrating physical scale prior to HSV Otsu foreground segmentation and tiling^8,15,23^ enabled frozen UNI2-h embeddings to support competitive staging even with a simple support vector machine baseline, substantially outperforming whole-image convolutional classification^3^.

Architectural comparisons further reflected smear biology. Whereas intact tissue biopsies possess conserved spatial layout suited to Transformer models such as Positional TransMIL^20,22^, fluid-suspended vaginal smears scatter cells arbitrarily across the slide, making diagnosis reliant on local cell morphology and slide-wide cell ratios^11,21^. Consequently, inter-patch self-attention in Positional TransMIL offered no accuracy advantage over Hybrid Sigmoid on Methylene Blue, slightly trailed on EstrousBank, and exhibited wider training–validation divergence across folds. Conversely, Hybrid Sigmoid benefited from two complementary mechanisms. Independent sigmoid gating with stabilized division avoided the background amplification of across-patch softmax pooling when target cells are sparse while preserving spatial interpretability^11,12,26,27^. In addition, concatenating the unweighted global summary vector consistently improved Macro F1 and probability calibration on transitional phases relative to the ablated control^8,20^.

Test error patterns closely mirrored the continuous endocrine estrous cycle^3,5,6^, occurring predominantly between physiologically adjacent stages (such as proestrus–estrus and metestrus–diestrus transitions) along the 4–5-day rhythm. Cohort comparisons also underscored the importance of sampling brief transitional windows: broader metestrus representation in our Methylene Blue cohort substantially improved per-stage F1 relative to EstrousBank despite similarly high ROC AUC values.

Despite strong cross-laboratory robustness within Methylene Blue, out-of-domain testing between Methylene Blue and polychromatic EstrousBank stains reduced performance markedly because monochromatic smears replace differential nuclear–cytoplasmic colors with variable blue-to-violet intensity gradients and dye precipitate^7,8^. Closing this colorimetric domain gap is a natural next step. Pooling polychromatic and Methylene Blue cohorts at a unified physical scale, applying luminance standardization^7^, domain-adversarial alignment^8^, or low-rank adaptation (LoRA) of UNI2-h^21^, and modeling continuous circular cycle trajectories rather than discrete boundaries^3^ could potentially enable a single stain-agnostic classifier. Because rat vaginal cytology follows the same four canonical stages and exfoliated cell types as mouse cytology, these scale-normalized MIL architectures may also prove adaptable to rat-only datasets once calibrated, trained, and validated on rat smears. Finally, deploying our trained Methylene Blue ensembles within the live MECC Overlay application (Supplementary Figs. S1–S2) removes file-transfer bottlenecks at the microscope while logging expert-verified screenshots to help expand multi-laboratory cohorts; moreover, the modular design allows individual laboratories to curate their own datasets, run the pre-processing pipeline, train these MIL architectures on alternative stains or species, and load custom checkpoints into the overlay interface rather than relying solely on Methylene Blue weights. Together, this three-laboratory dataset, scale-normalized framework, and interactive overlay provide a reproducible foundation for automated estrous tracking.

## Methods

### Animals and ethics statement

All procedures were approved by the Institutional Animal Care and Use Committees (IACUC) of Colorado State University (McCosh/Nestor laboratory, protocol #5843; Bobadilla laboratory, protocol #4555) and Kent State University (Piet laboratory, protocol #2118) in accordance with the National Institutes of Health (NIH) Guide for the Care and Use of Laboratory Animals and reported following Animal Research: Reporting of In Vivo Experiments (ARRIVE) guidelines^28^ (https://arriveguidelines.org). Vaginal lavage collection was minimally invasive and required no anesthesia or euthanasia.

At Colorado State University, female C57BL/6J (Jackson Laboratory, Stock #000664) and C57BL/6NJ (Stock #005304) mice (8–36 weeks of age in McCosh/Nestor; 6–8 weeks in Bobadilla) were housed (> 2 mice/cage; vivarium Research Resource Identifier [RRID]: SCR_022157) under a 12-h light/12-h dark cycle (lights on 06:00) with *ad libitum* chow (Teklad Global 2918) and water. At Kent State University (Piet), female *Kiss1*-hrGFP (Stock #023425), *Nms*-iCre (Stock #027205)×*Kiss1*-hrGFP, and *Nms*-iCre×tdTomato (Stock #007909) mice (8–24 weeks) were group-housed (3–4/cage; individually ventilated cages, 23 ± 2 ^∘^C, 35–45% humidity, 12-h light/12-h dark, lights on 07:00 Eastern Standard Time [EST] / 08:00 Eastern Daylight Time [EDT]) with *ad libitum* Purina Prolab 5P00 diet (TR Last) and water.

### Vaginal lavage and Methylene Blue staining

Institutional variations in lavage and aqueous Methylene Blue staining introduced authentic preparation heterogeneity^4,5^. In the McCosh/Nestor laboratory (collected 15:00–16:00), 20–50 *μ*L distilled water was aspirated 5–15 times, smeared, air-dried, dipped in 0.1% weight/volume (w/v) Methylene Blue for 15–30 s, flicked off, and dried. In the Bobadilla laboratory, 30 *μ*L deionized (DI) water was pipetted onto the vaginal opening, aspirated 4–6 times, smeared onto slides, air-dried, and immersed in a Coplin jar with 0.1% (w/v) Methylene Blue (Thermo Scientific; 1: 10 from 1% w/v stock) for 4 min, drained, and air-dried for 10–15 min. In the Piet laboratory, 2–3 *μ*L DI water or 0.9% sterile saline was aspirated, streaked onto uncharged slides, air-dried, stained on-slide with 100–200 *μ*L 0.25–0.35% (w/v) Methylene Blue (Thermo Scientific) for 10–20 s (optional 5–10 s re-application), tilted to drain, and wicked dry.

### Dataset curation and stratified partitioning

We curated two mouse cytology cohorts (Fig. 1). First, EstrousBank (H&E, Giemsa, and Shorr stains)^3^ was filtered to exclude rat (*Rattus norvegicus*) samples, retaining *N* = 4926 mouse micrographs from Sutoh and Goard^3,9^ (Fig. 1a,c). Second, *N* = 4423 Methylene Blue mouse micrographs from McCosh/Nestor, Bobadilla, and Piet received consensus stage labels (proestrus, estrus, metestrus, diestrus) based on nucleated epithelial cells, cornified cells, and leukocytes^5,6^ (Fig. 1a,c). Here, consensus was defined as a stage label agreed upon by two raters, each with prior experience staging at least 1000 cytology micrographs. Specifically, micrographs from each contributing site were independently staged by two experienced raters within that laboratory (two raters in McCosh/Nestor, two in Bobadilla, and two in Piet), and any discrepancies were resolved through re-evaluation and discussion until agreement was reached.

Each cohort was independently partitioned into training (70%), validation (15%), and hold-out test (15%) splits via two-stage stratified splitting in scikit-learn (seed 42) balanced jointly by stage and laboratory (Fig. 1b). For 5-fold cross-validation, training and validation splits formed unified development sets (*N* = 4187 EstrousBank; *N* = 3763 Methylene Blue), keeping the 15% test sets strictly isolated.

### Physical spatial calibration and foreground patch extraction

Micrographs spanned diverse optical systems (Fig. 2a): McCosh/Nestor used an Echo Revolve (4032 × 3040 px, 4 × objective, 1.6229 × –2.0 × digital zoom; MPP = 0.435–0.536 *μ*m/px); Bobadilla used an Omano brightfield microscope with a Celestron 5-megapixel (MP) complementary metal-oxide-semiconductor (CMOS) imager (30 × eyepiece equivalent; 2592 × 1944 px; stage-micrometer-calibrated 10 × at MPP = 0.218 *μ*m/px and 4 × at 0.546 *μ*m/px) and an Echo Revolve (4032 × 3040 px; 10 × at 0.348 *μ*m/px, 4 × at 0.435 *μ*m/px); and Piet used an AmScope B120C-E5 light-emitting diode (LED) microscope with a 5.0 MP camera at 10 × (MPP = 0.216 *μ*m/px; 2592 × 1944 px).

To standardize apparent cell size, micrographs were isotropically rescaled using *s* = MPP_source_/MPP_target_ to dimensions *W*^′^ = round(*W* ⋅ *s*) and *H*^′^ = round(*H* ⋅ *s*) via bicubic interpolation in OpenCV (v4.12.0.88; Fig. 2b). Methylene Blue used the McCosh/Nestor training mean reference (MPP_target_ = 0.496 *μ*m/px, fallback 0.794 *μ*m/px); EstrousBank used Sutoh scale-bar/objective MPPs^9^ with Goard micrographs^3^ matched by reported magnification. Each rescaled red, green, blue (RGB) image was converted to HSV space, and global Otsu thresholding^23^ on the saturation channel (***S***) generated a binary foreground mask ***M*** ∈ {0,255}*^H^*^′×*W*′^ robustly across illumination variations^8,15,20^ (Fig. 2c). Rescaled slides and masks were tiled using a non-overlapping 160 × 160 px stride (boundary-snapping at *W*^′^ − 160 and *H*^′^ − 160 to preserve edges); tiles with ≥ 1% foreground (≥ 256/25,600 non-zero pixels) were upsampled to 224 × 224 px (***p****_i_* ∈ ℝ^3×224×224^) via Pillow (v12.0.0) Lanczos resampling and saved as lossless Portable Network Graphics (PNG) files with top-left coordinates (*x_i_*, *y_i_*). One EstrousBank hold-out test slide yielded zero foreground tiles under Otsu thresholding and was excluded from test evaluation, leaving *N* = 738 evaluated slides.

### Vision transformer feature extraction

Morphological embeddings were extracted without backbone fine-tuning using frozen UNI2-h (MahmoodLab/UNI2-h, Hugging Face Hub v1.2.3, timm v1.0.22; Fig. 2d)^15,18^, a ViT^13,14^ configured for 224 × 224 inputs (14 × 14 patch size, 24 blocks, 24 heads, embedding dimension 1536, 8 register tokens, LayerScale 10^−5^, Swish-gated linear unit [SwiGLU] multilayer perceptrons [MLPs] with sigmoid linear unit [SiLU] activation, expansion ratio 5.33334). Each patch ***p****_i_* (*i* ∈ {1, … , *N*}) was scaled to [0,1], ImageNet-standardized (***μ*** = (0.485,0.456,0.406), ***σ*** = (0.229,0.224,0.225)), and encoded (batch size 32) into ***f****_i_* ∈ ℝ^1536^. Slide descriptors ***F*** = [***f***_1_, … , ***f****_N_*]^T^ ∈ ℝ*^N^*^×1536^ (float32), non-negative integer coordinates ***C*** = [(*x*_1_, *y*_1_), … , (*x_N_*, *y_N_*)]^T^ ∈ ℕ*^N^*^×2^ (int64), and patch counts were serialized as PyTorch tensors (Fig. 2e).

### Multiple-instance learning architectures

Whole-slide classification across variable tile counts *N* was formulated as weakly supervised MIL^10,11^ in PyTorch (v2.5.1) following Figs. 3–4.

#### Shared projector and global summary vector

To reduce parameters and regularize training, UNI2-h bags ***F*** ∈ ℝ*^N^*^×1536^ are compressed to ***P*** ∈ ℝ*^N^*^×*d*^ via linear projection (***W****_P_* ∈ ℝ^1536×*d*^, ***b****_P_* ∈ ℝ*^d^*), rectified linear unit (ReLU) activation, and dropout (*p* = 0.25), where *d* = 256 for Hybrid Sigmoid (and EstrousBank Positional TransMIL) and *d* = 512 for Methylene Blue Positional TransMIL (Fig. 3a,b). Hybrid Sigmoid immediately computes the unweighted Global Summary Vector (***g*** ∈ ℝ*^d^*) via equation (1):

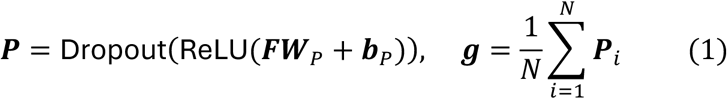

#### 2D positional encoding and Transformer encoder

Positional TransMIL^22^ incorporates stride-normalized coordinates (*x̃_i_* = *x_i_*/160, *ỹ_i_* = *y_i_*/160) via standard 2D sinusoidal positional encodings^24^ PE(***C***) = [PE*^x^*‖PE*^y^*] ∈ ℝ*^N^*^×*d*^ (PE*^x^*_(*i*,2*k*)_ = sin(*x̃_i_ω_k_*), PE^x^_(*i*,2*k*+1)_ = cos(*x̃_i_ω_k_*), and Identically for *ỹ_i_* across *ω_k_* = exp(−2*k*ln(10,000)/(*d*/2)) for *k* ∈ {0, … , *d*/4 − 1}). Adding PE(***C***) to ***P*** passes through a two-layer, four-head Transformer Encoder^14,24^ (feedforward dimension 2*d*, dropout *p* = 0.30) to yield contextualized tokens ***T*** ∈ ℝ*^N^*^×*d*^ and updated Global Summary Vector ***g*** via equation (2) (Fig. 4a–c), setting downstream features ***H*** ∈ ℝ*^N^*^×*d*^ as ***H*** = ***P*** (Hybrid Sigmoid) or ***H*** = ***T*** (Positional TransMIL):

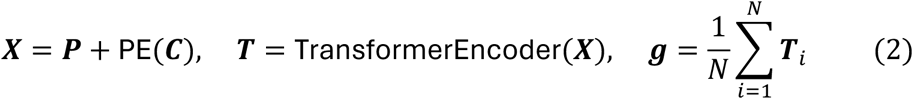

#### Gated attention

Tile features ***H*** enter four independent Phase Branches (*c* ∈ {*P*, *E*, *M*, *D*}; Fig. 3c, Fig. 4d), where gated attention^12^ (ℎ = 64, or ℎ = 128 in Methylene Blue Positional TransMIL; ***W****_V_*_,*c*_, ***W****_U_*_,*c*_ ∈ ℝ*^d^*^×ℎ^, ***w****_a_*_,*c*_ ∈ ℝ^ℎ×1^) assigns independent patch weights *a_c_*_,*i*_ ∈ (0,1) via logistic sigmoid *σ*(⋅) in equation (3), allowing non-target slides to receive near-zero weights unlike across-patch softmax^11,12^:

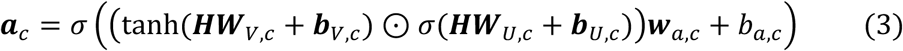

#### Stabilized aggregation

Because independent sigmoid weights need not sum to one, each branch divides the weighted sum by ∑_*i*=1_^*N*^ *a_c_*_,*i*_ + *ε* (*ε* = 10^−6^) to normalize smear cellularity^12^ while preventing zero division in empty or non-target slides^11^, producing local branch descriptors ***m****_c_* ∈ ℝ*^d^* via equation (4):

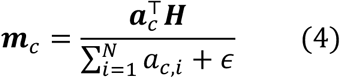

#### Hybrid fusion, branch classifier, and ablation configuration

Each branch concatenates local summary ***m****_c_* with global vector ***g*** via Hybrid Fusion (***h****_c_* = [***m****_c_*‖***g***] ∈ ℝ^2*d*^)^8,20^ and scores a two-layer branch Classifier (***W***_1,*c*_ ∈ ℝ^2*d*×ℎ^, ReLU, dropout *p* = 0.30, ***w***_2,*c*_ ∈ ℝ^ℎ×1^) to compute each phase logit *z_c_* ∈ ℝ via equation (5) (Fig. 3d, Fig. 4e):

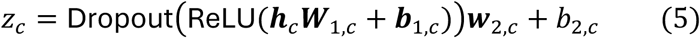

Across all four branches, logits ***z*** = [*z_P_*, *z_E_*, *z_M_*, *z_D_*]^T^ ∈ ℝ^4^ are normalized via softmax (***ŷ*** = softmax(***z***) ∈ (0,1)^4^) alongside the spatial Attention Map ***A*** = [***a****_P_*, ***a****_E_*, ***a****_M_*, ***a****_D_*] ∈ (0,1)*^N^*^×4^. To isolate ***g***, the ablated control (Hybrid_Sigmoid_Ab) preserves projection (*d* = 256), four-branch gated attention (ℎ = 64), and stabilized aggregation (equations (1) and (3)–(4)) while omitting ***g*** fusion (***W***_1,*c*_ ∈ ℝ^256×64^, dropout *p* = 0.60).

### Model training, cross-validation, and benchmark baselines

#### Cross-validation and optimization protocol

All MIL models underwent 5-fold stratified cross-validation (*K* = 5, seed 42) on each development cohort (*N* = 4187 EstrousBank; *N* = 3763 Methylene Blue; Fig. 5). To address stage imbalance without patch oversampling, training folds combined inverse-frequency slide sampling (*w_y_* = 1/*N_y_*, weighted replacement) with multi-class Focal Loss^29^ (ℒ_Focal_ = −(1 − *p_t_*)*^γ^*log(*p_t_*), focusing parameter *γ* = 2.0, softmax target probability *p_t_* = exp(*z_y_*)/∑*_c_*_∈{*P*,*E*,*M*,*D*}_ exp (*z_c_*)). Using native batch size 1 with 32-slide gradient accumulation, models trained for 40 epochs via adaptive moment estimation with decoupled weight decay (AdamW)^30^ (learning rate LR = 5 × 10^−5^ and weight decay WD = 1 × 10^−2^ for Hybrid Sigmoid; 2 × 10^−5^, 5 × 10^−2^ for Hybrid_Sigmoid_Ab; 1 × 10^−5^, 5 × 10^−2^ for Positional TransMIL), annealing LR by 0.1 after 3 stagnant epochs and saving the lowest validation loss checkpoint (Δ = 0.002). In-domain and out-of-domain hold-out test predictions (Table 1) averaged post-softmax probabilities across the five fold checkpoints^31^.

#### Benchmark baselines

In scikit-learn (v1.7.2), SVM_Baseline concatenated slide-wide mean and max UNI2-h pooling^8,12^ (***f***_SVM_ = [mean(***F***)‖max(***F***)] ∈ ℝ^3072^), standardized descriptors using training statistics, and fitted a balanced-weight radial basis function (RBF) support vector classifier (SVC) with Platt scaling (seed 42) tuned via 3-fold Macro-F1 grid search over *C* ∈ {0.1,1,10,100} and *γ* ∈ {scale,auto, 0.1,0.01}. The published pre-trained EstrousNet CNN^3^ was evaluated directly on both test sets (Table 1).

### Live microscope overlay application

The MECC Overlay application launches through a mode-selection and dependency-verification menu (Supplementary Fig. S1) and renders a frameless, always-on-top translucent viewport accompanied by detachable control and status panels whose screen coordinates persist across sessions (Supplementary Fig. S2). Microscope and objective calibrations (MPP) are stored in a persistent hardware profile, while an integrated batch-indexing utility generates chronological slide queues standardized by experimenter prefix, subject identifier, experimental condition, and collection date. During live capture, the framed screen region is converted to RGB, rescaled via bilinear interpolation to the Methylene Blue reference resolution (MPP_target_ = 0.496 *μ*m/px), and processed through the foreground tiling and frozen UNI2-h extraction pipeline described above. To support real-time inference on standard laboratory laptops, the engine executes half-precision (FP16) graphics processing unit (GPU) operations when available (falling back to central processing unit [CPU] execution otherwise), dynamically throttles tile batch size from 8 down to 2 on devices with < 6 GB video random-access memory (VRAM), and flushes GPU cache before and after each capture. Pre-softmax logits from all five Methylene Blue cross-validation fold checkpoints are averaged prior to softmax normalization, with optional Manual Mode bypassing neural inference entirely. In Data Collection Mode (1–5 captures per slide), multi-capture slide labels are resolved automatically by majority vote across recorded human decisions (triggering an interactive tie-breaker prompt when captures split evenly) and protected by atomic single-step undo rollback, file-lock detection, and automatic session resumption at the first incomplete slide.

### Statistical analysis and software implementation

Models were ranked by unweighted Macro F1 across per-stage scores (F1*_c_* = 2 TP*_c_*/(2 TP*_c_* + FP*_c_* + FN*_c_*), where TP*_c_*, FP*_c_*, and FN*_c_* denote true positives, false positives, and false negatives for stage *c*; Table 1), one-versus-rest ROC AUC^26^, and Expected Calibration Error (ECE = ∑*^B^_b_*_=1_ (|*I_b_*|/*M*) |acc(*I_b_*) − conf(*I_b_*)|, *B* = 10 bins on (0,1])^20,25^. Stage attention weights ***A*** ∈ (0,1)*^N^*^×4^ were mapped back onto 160 × 160 tile origins (*x_i_*, *y_i_*) for interpretability^12,27^ (Fig. 3d, Fig. 4e).

Experiments ran on Windows 11 (Intel Core i7-10700K CPU, 3.80 GHz, 32 GB random-access memory [RAM], NVIDIA GeForce RTX 2070 Super GPU, 8 GB VRAM) using Python (v3.10.19; https://www.python.org), JupyterLab (v4.0.11; https://jupyter.org), PyTorch (v2.5.1, CUDA v11.8; https://pytorch.org), torchvision (v0.20.1), timm (v1.0.22; https://github.com/huggingface/pytorch-image-models), Hugging Face Hub (v1.2.3; https://huggingface.co/MahmoodLab/UNI2-h), OpenCV (v4.12.0.88; https://opencv.org), Pillow (v12.0.0; https://python-pillow.org), scikit-learn (v1.7.2; https://scikit-learn.org), SciPy (v1.15.3; https://scipy.org), NumPy (v2.2.6; https://numpy.org), pandas (v2.3.3; https://pandas.pydata.org), Matplotlib (v3.10.7; https://matplotlib.org), seaborn (v0.13.2; https://seaborn.pydata.org), PyQt5, mss, openpyxl, xlsxwriter, tkcalendar, and diagrams.net (https://www.diagrams.net).

### Use of generative artificial intelligence

Google Gemini (Google DeepMind; https://gemini.google.com) was used to assist with iterative neural network architecture exploration, software development, and manuscript drafting and editing. All experimental designs, architectural decisions, code implementations, statistical analyses, and final manuscript text were critically reviewed, verified, and approved by the human authors, who assume full responsibility for the integrity and accuracy of the work.

## Data availability

The public EstrousBank vaginal cytology repository used to derive the mouse-only polychromatic cohort (*N* = 4926) is freely available via the EMBL-EBI BioImage Archive under accession S-BIAD545 (https://www.ebi.ac.uk/biostudies/studies/S-BIAD545). The newly curated three-laboratory Methylene Blue mouse vaginal cytology dataset (*N* = 4423 micrographs, consensus stage labels, microscope MPP calibration metadata, and stratified split manifests) will be deposited in Zenodo (Digital Object Identifier [DOI]: 10.5281/zenodo.25101676; https://doi.org/10.5281/zenodo.25101676) and made publicly available upon publication; data are available from the corresponding author upon reasonable request during peer review.

## Code availability

Source code for image preprocessing, model training and evaluation, and the MECC Overlay live microscope application will be made publicly available upon publication via GitHub (https://github.com/gman12212/Mouse-Estrous-Cycle-Classifier). Trained downstream Methylene Blue MIL classifier checkpoints (Hybrid Sigmoid and Positional TransMIL) are not publicly redistributed in accordance with the CC-BY-NC-ND 4.0 license terms of the upstream UNI2-h encoder and are available from the corresponding author upon reasonable request for non-commercial, academic research use only. Pre-trained UNI2-h backbone weights are not redistributed; users must register individually and obtain access directly via Hugging Face (https://huggingface.co/MahmoodLab/UNI2-h).

## Acknowledgements

The authors thank Ellie Griffith, Mariah Harned, Jordan Russelavage, and Michael Kirby for their assistance on this project. This work was supported by the National Institute of Child Health and Human Development of the National Institutes of Health under award number R01HD109337 (R.P.).

## Author contributions

G.G.E. and A.-C.B. conceived and designed the study. G.G.E. developed the preprocessing pipeline, MIL architectures, evaluation scripts, and MECC Overlay application, analyzed the results, and drafted the manuscript. M. E. C. helped establish the vaginal lavage, Methylene Blue staining, and estrous staging protocols in the Bobadilla laboratory. S.P., A.N.R., C.L.W., T. N. L., C. P. R., and E.S. collected vaginal cytology micrographs and performed consensus stage labeling. R.P., C. C. N., R. B. M., and A.-C.B. supervised animal experiments, data collection, and study design. All authors reviewed and approved the final manuscript.

## Additional information

### Supplementary Information

accompanies this paper in the separate Supplementary Information file (Supplementary Figs. S1–S2).

