## Supplementary Figures S1 and S2 for "Mouse estrous cycle classifier: a multiple-instance learning framework for vaginal cytology staging"

[1]Department of Biomedical Sciences, Colorado State University, Fort Collins, CO, 80523, USA
[2]Brain Health Research Institute and Department of Biological Sciences, Kent State University, Kent, OH, 44242, USA
[*]Corresponding author: AC.Bobadilla@colostate.edu


---

**(a)**

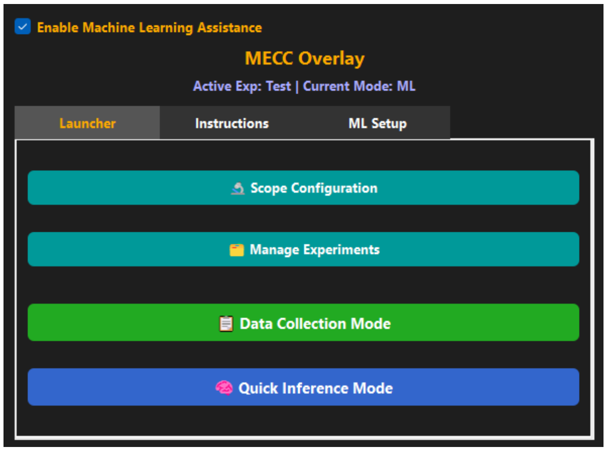



**(b)**

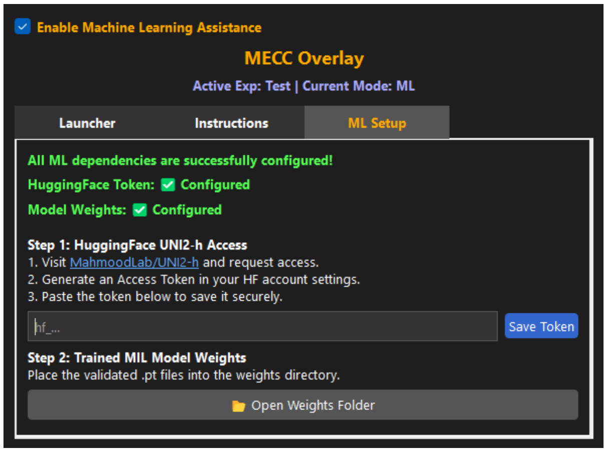



**Supplementary Figure S1.** Configuration, launcher interface, and dependency verification for the Mouse Estrous Cycle Classifier (MECC) Overlay desktop application. (a) Main menu launcher displaying the opt-in machine learning toggle (*Enable Machine Learning Assistance*), active experiment status, hardware *Scope Configuration* module for registering microscope objectives and microns-per-pixel (MPP) calibrations, *Manage Experiments* module for generating sequential slide indices, structured *Data Collection Mode*, and unlogged *Quick Inference Mode*. (b) Machine learning setup panel verifying Hugging Face authentication for the frozen UNI2-h vision transformer encoder alongside local pre-trained 5-fold Methylene Blue checkpoint weights for Hybrid Sigmoid and Positional TransMIL.

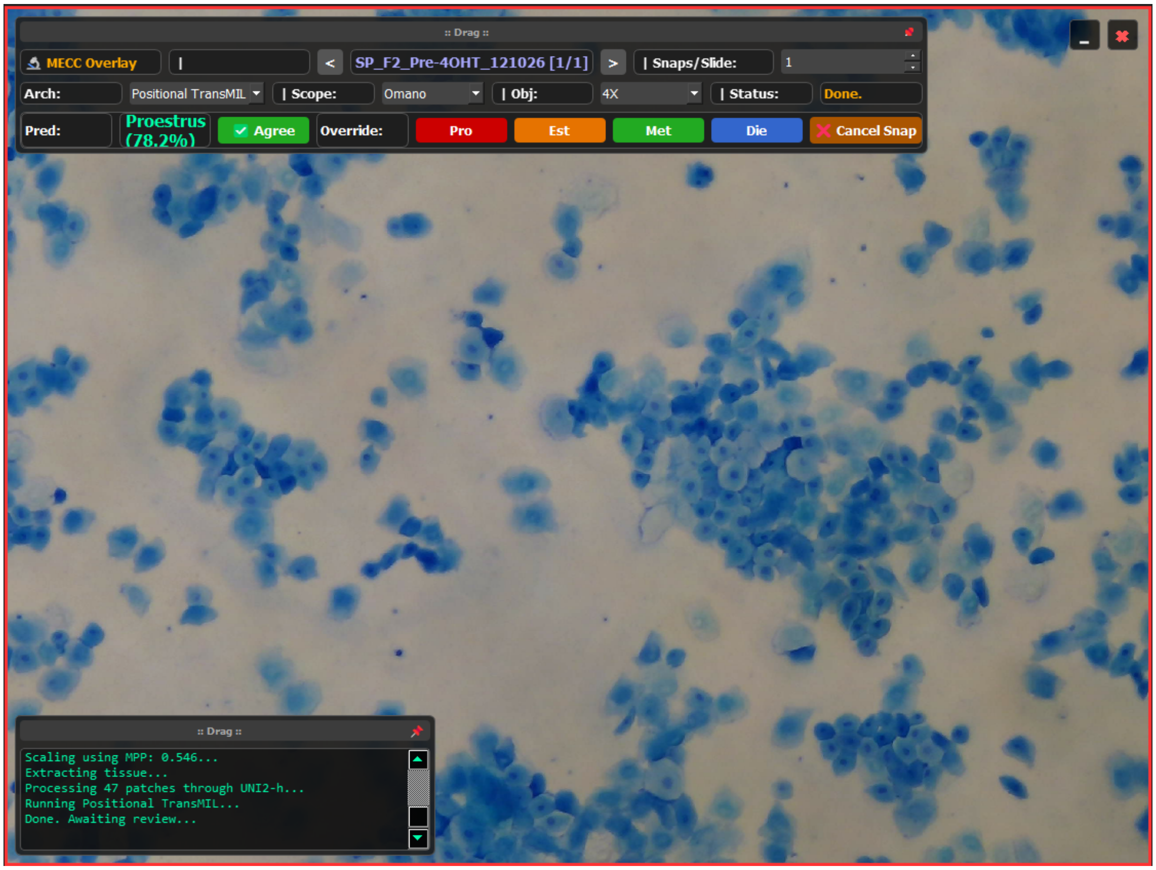


**Supplementary Figure S2.** Real-time microscope viewport capture, ensemble inference, and human-in-the-loop consensus logging in the MECC Overlay application. Resizable transparent red crop frame positioned directly over a live 4× Methylene Blue mouse vaginal smear feed. The detachable top control bar tracks the active slide identifier and per-slide capture progress, selects the pre-trained Methylene Blue architecture, microscope, and MPP-calibrated objective, and displays the 5-fold ensemble stage prediction and confidence alongside one-click confirmation (*Agree*), manual four-stage override buttons (*Pro*, *Est*, *Met*, *Die*), and capture cancellation (*Cancel Snap*). The detachable bottom terminal logs live MPP spatial rescaling, HSV Otsu foreground patch extraction, UNI2-h encoding, and MIL ensemble execution prior to saving the viewport PNG screenshot and updating the structured per-capture and slide-level summary spreadsheets.
